# Soil aggregates as islands: cluster sizes critically shape microbial biodiversity and community assembly

**DOI:** 10.64898/2026.11.30.769937

**Authors:** Nicholas Medina

## Abstract

Soils hold over half of Earth’s biodiversity, yet how so many microbes coexist in soil remains unclear. Soil aggregates may serve as habitat island patches, where island biogeography predicts richness tracking surface area, while metacommunity theory may explain how many small, separated patches help maintain diversity. Here, in a neotropical coffee agroforest, 1) microbial species richness increased with soil aggregate surface area, but was distributed more evenly than soil mass, 2) fungal but not bacterial assembly shifted with size, with increasing dispersal limitation over drift, contrasting assumptions of stronger determinism or selection, and 3) phylum-level drift and dispersal limitation crossed at 125-500 µm near the typical 250 µm micro-/macro-aggregate boundary, suggesting that intermediate aggregates may serve as ‘critical clusters’ within soil aggregate hierarchies. Results help extend aggregate hierarchy and island biogeography theories into soil microhabitats, supporting soil structure benefits to agricultural biodiversity.

**Competing interests:** The author declares no competing interests.

**Data statement:** Code stored at github.com/nmedina17/microbes.

## Introduction

Soils hold over half of Earth’s biodiversity (Bahram *et al*. 2018; Averill *et al*. 2022; Baldrian *et al*. 2022; Anthony *et al*. 2023), including novel taxa (Talbot *et al*. 2014; Tedersoo *et al*. 2020) key for soil functions (Glassman *et al*. 2018). How this biodiversity is maintained remains a core question (Martiny *et al*. 2006; Liu *et al*. 2022), with implications for genetic variation (Escalas *et al*. 2022) and functions (Nelson *et al*. 2016; Wilhelm *et al*. 2023) such as nutrient cycling (Crowther *et al*. 2019; Högberg *et al*. 2020; Sokol *et al*. 2022) and climate change (Větrovský *et al*. 2019; Jansson and Hofmockel 2020), such as under sustainable land management (Perfecto and Vandermeer 2010). In addition to environmental filtering (Glassman *et al*. 2017), microbial biodiversity and likely complexity (Galiana *et al*. 2022) increase predictably with spatial scale (Horner-Devine *et al*. 2004, 2007; Locey and Lennon 2016; Grilli 2020), as species-area theory predicts (MacArthur and Wilson 1963), but in soils may reverse (Bach *et al*. 2018). Reconciling such deviations (Glassman *et al*. 2017) and scale effects (Bahram *et al*. 2015; Guerra *et al*. 2020) ultimately requires parsing underlying assembly processes.

Community assembly frameworks help link spatial patterns to underlying species population processes, comprising drift, selection, dispersal, and diversification (Vellend 2010; Hanson *et al*. 2012; Nemergut *et al*. 2013; Evans *et al*. 2017; Mougi 2019; Vila *et al*. 2019). This builds on coexistence theory (Chesson 2000; Levine 2000; Barabás *et al*. 2018), which implies niche saturation and stochastic immigrant persistence (Kinnunen *et al*. 2018), with selection defined as fitness differences (Orr 2009). Recent work adds complex processes to this framework (HilleRisLambers *et al*. 2012; Hawlena 2022), such as refugia (Hopf and Hopf 1985; Vandermeer 2021), intransitive competition (Allesina and Levine 2011; Vandermeer 2011; Soliveres *et al*. 2015; Gallien *et al*. 2017; Levine *et al*. 2017) and higher-order interactions (Werner 1992; Bairey *et al*. 2016; Gibbs *et al*. 2022), which also occur among microbes (DeAngelis *et al*. 2008; Heilmann *et al*. 2015; Swain *et al*. 2022). However, their relative importance across spatial gradients remains open (Chase and Myers 2011; Vellend *et al*. 2014; Dini-Andreote *et al*. 2015; Blaser *et al*. 2016; Dong *et al*. 2021; Liao *et al*. 2022).

Spatial separation shapes communities (Levin 1992) and other interdisciplinary phenomena (Pachepsky and Hill 2017), but its likely effects on soil microbial assembly remain unclear, notably among soil aggregates at fine scales, including in rarer habitats. Habitat fragmentation (Haddad *et al*. 2015) motivated theories of island biogeography (MacArthur and Wilson 1963), meta-population (Levins 1969), meta-community (Leibold *et al*. 2004), and meta-ecosystems (Loreau *et al*. 2003). In soils, recent perspectives highlight pore and aggregate structure effects (Or *et al*. 2007; Rabot *et al*. 2018; Vogel *et al*. 2022) on nutrient cycling (Six and Paustian 2014; Kravchenko *et al*. 2019a), diversification (Rillig *et al*. 2017), food webs (Erktan *et al*. 2020; Hajian-Forooshani *et al*. 2020; Longmeyer *et al*. 2026), and stability (Medina and Vandermeer 2023). Aggregates self-organize hierarchically via bacterial residues and fungal hyphae (Tisdall and Oades 1982) and likely mediate assembly (Leibold *et al*. 2022) by changing connections among competing, co-metabolizing (Lopez and Wingreen 2022) and dispersing populations. Micro-aggregates (<250 µm) hold stable mineral-associated carbon and macro-aggregates more labile particulate carbon (Totsche *et al*. 2018), but microbial functional redundancy (Allison and Martiny 2008) makes chemical niches a useful (Liao *et al*. 2022) yet insufficient explanation. Instead, aggregates may act as partly connected islands (Rillig *et al*. 2017; Wilpiszeski *et al*. 2019), shaping species richness and distributions (Ostling 2000; Harte *et al*. 2005; Jackson *et al*. 2014; Glassman *et al*. 2017).

How hierarchical soil aggregation mediates soil microbial biodiversity persistence remains unclear. Species-area relationships predict that biodiversity tracks habitat area, *i.e*. soil aggregate surface area, assuming all area is equally habitable (Chase *et al*. 2019). Using soil aggregate hierarchy theory, which describes a fractal power-law patch distribution (exponent *D*), this hypothesis predicts that richness scales with aggregate surface area (exponent *z*) as expected from *D*. As in pore-based percolation theory (Koestel *et al*. 2018) and critical transitions (Scheffer *et al*. 2009; Vandermeer and Jackson 2018), such hierarchies may also contain ‘critical clusters’, intermediate sizes at which nested particles become connected enough to change system-wide dynamics, potentially concentrating shifts in community assembly near the micro-/macro-aggregate boundary. Similarly, microbial cooperation (Kerr *et al*. 2002; West *et al*. 2006; Kiers and Denison 2008; Gore *et al*. 2009; Kiers *et al*. 2011; Allen *et al*. 2013; Nadell *et al*. 2016; Dal Co *et al*. 2020), metabolic cross-feeding (Allison 2005; Morris *et al*. 2012), and dispersal-limited metapopulations (Levins 1969) may yield similar increasing diversity patterns. In contrast, metacommunity theory (Leibold *et al*. 2004) suggests that differential dispersal or motility (Dechesne *et al*. 2010) rates, patch heterogeneity and dynamics, including spatially explicit competition (Foster and Bell 2012), may yield opposite patterns, where separation among many small soil micro-aggregates may maintain biodiversity better than larger but fewer soil macro-aggregate patches (Carson *et al*. 2010; Tecon and Or 2017; Bach *et al*. 2018). Accordingly, such metacommunity processes would weaken species-area predictions, such that richness is more even across sizes or higher among smaller and lower among larger aggregates (*e.g. z* ≤ *D*), resembling coalescence (Rillig *et al*. 2015). These predictions may also differ between bacteria and fungi (See *et al*. 2022) and with dormancy, which may buffer small populations against local extinction, among other dynamics (Carini *et al*. 2016; Wisnoski *et al*. 2019; Sorensen and Shade 2020). In reality, mechanisms driving soil biodiversity in both directions with soil aggregation may co-occur, in which case observed patterns should reflect the balance between cooperative and competitive processes. To test these hypotheses, scaling exponents linking soil aggregate patch size with microbial diversity offer a standardized metric to help distinguish neutral or passive area effects from additional, more active ecological mechanisms. Soil aggregation also likely has implications for potential microbial functions. For example, larger aggregates can acquire internal hypoxic zones (Sexstone *et al*. 1985; Lacroix *et al*. 2023), which may have implications beyond species richness such as for carbon storage (Kravchenko *et al*. 2015; 2019a), metabolic diversity (Borer *et al*. 2018), and greenhouse gas production (Wang *et al*. 2019; Kravchenko *et al*. 2019b). Soil aggregates also differ in organic matter chemistry, where micro-aggregates hold more stable and pre-processed mineral-associated organic matter (MAOM; Totsche *et al*. 2018), and macro-aggregates hold more labile particulate organic matter (POM; Lavallee *et al*. 2020) potentially favoring relatively more copiotrophs and saprotrophs. Such oxygen and resource differences may then favor distinct microbial life strategies and functions among aggregate sizes (Liao *et al*. 2022), although functional redundancy may weaken these links (Allison and Martiny 2008). Specific taxon groups may also respond differently with soil aggregate size, as network complexity can scale with area (Galiana *et al*. 2022), trading off with stability (Yonatan *et al*. 2022), and cooperation also depends on proximity (Pacheco *et al*. 2019; Tan *et al*. 2022).

This study asked how soil aggregates structure microbial biodiversity and assembly (Vellend 2010; Nemergut *et al*. 2013) in a shaded coffee agroforest (Vandermeer *et al*. 2008; 2019). Assuming bounded chemical variation within size fractions, it was hypothesized that aggregation follows continuous distributions (Dong *et al*. 2021) and increases deterministic processes (Liao *et al*. 2022), such as transitive competition and exclusion, relative to drift, lowering alpha diversity, or species richness (Bach *et al*. 2018) and beta diversity in larger aggregates. This would contrast island biogeography, which would predict higher richness in larger aggregate ‘islands’ via less extinction of immigrants, and assumes less influence of antagonistic interactions in speciose communities on larger patches.

## Methods

### Study site selection

Soil was collected from Finca Irlanda (15.1732729, -92.3365757), a 45 ha shaded coffee agroforest in Chiapas, Mexico (Philpott 2006), at *ca*. 1040 m elevation, with a warm, humid and seasonally dry climate (mean annual temperature 22.9 °C, annual precipitation 2844 mm; WorldClim 2.1, Fick and Hijmans 2017, 1970-2000, 1 km; via *geodata*, Hijmans 2026) and soils mapped as likely Andosols based on SoilGrids (Poggio *et al*. 2021) using *soilDB* (Beaudette et al. 2026). The study site is of broad relevance (Toju *et al*. 2018) and is well-studied (Vandermeer *et al*. 2019), with emphasis on the keystone ant *Azteca sericeasur* (Vandermeer *et al*. 2021) known for key ant-plant mutualisms (Janzen 1973) and exhibiting dynamic (Vandermeer *et al*. 2008) yet indiscriminate nesting (Li *et al*. 2016). Extending prior site-level work (Medina *et al*. 2026), samples were taken from nine paired ant nest-control sites (10 trees, 40 cores).

### Soil sample collection and aggregate isolation

Four cores were taken using a slide-hammer (5.5 cm wide, 10 cm deep; AMS Inc, American Falls, ID, USA) one m from each tree trunk in cardinal directions, transported on ice within six h, oven-dried at 60 °C for 24-72 h, weighed, and composited by tree. Aggregate fractions were separated with a 2000, 500, 250, 125, and 63 µm sieve stack shaken at approx. 30 oscillations per min, yielding six fractions (>2000, 500-2000, 250-500, 125-250, 63-125, and <63 µm); the open-ended >2000 and <63 µm fractions are labeled 4000 and 32 µm in figures.

### Soil DNA extraction and sequencing

Soil DNA was extracted from 0.15 g per fraction with the DNeasy PowerLyzer PowerSoil kit (QIAGEN, Ann Arbor, MI, USA), replacing half the PowerBead solution with 1 M phosphate buffer (pH 7) and adding a 65 °C, 10 min incubation to reduce DNA sorption. MiSeq sequencing (Illumina, San Diego, CA, USA) at the University of Michigan Microbiome Sequencing Core amplified bacterial 16S V4 (Caporaso *et al*. 2012; Kozich *et al*. 2013) and ITS2 regions (Schoch *et al*. 2012) with 5.8S-Fun/ITS4-Fun primers (Taylor *et al*. 2016) with touchdown PCR as needed.

### Bioinformatics

Sequences were resolved to amplicon sequence variants (ASVs) (Callahan *et al*. 2017) rather than OTUs (Schloss *et al*. 2009; Chen *et al*. 2013; Dufresne *et al*. 2019; Schloss 2020) for fine-scale diversity (Van Rossum *et al*. 2020) with low impact on results (Nguyen *et al*. 2015; Glassman *et al*. 2017), though large datasets remain challenging (Wang *et al*. 2016; Lücking *et al*. 2020; Phukhamsakda *et al*. 2022). Processing used the *DADA2* 1.28.0 ITS workflow (Callahan *et al*. 2016) using R v4.3 (R Core Team 2023), with forward reads only (Argiroff *et al*. 2022), *cutadapt* trimming (Martin 2011), and ‘truncQ’ and ‘maxEE’ raised to eight (Rolling *et al*. 2022). Taxonomy used the naïve Bayesian classifier (Wang *et al*. 2007) with SILVA (Quast *et al*. 2012; Glöckner *et al*. 2017) v132 (Callahan 2018) and UNITE v9.0 (Abarenkov *et al*. 2010; Nilsson *et al*. 2019) databases (Abarenkov *et al*. 2022). This yielded 145,205 16S and 198,323 ITS reads with ≥99% and ≥95% coverage (Chao and Jost 2012; computed with *entropart*, Marcon and Hérault 2015) and 3,427 bacterial and 1,633 fungal ASVs. Functions were assigned with FAPROTAX (Louca *et al*. 2016) for soils (Sansupa *et al*. 2021) and FungalTraits (Põlme *et al*. 2020) via the *microeco* workflow. Functions were assigned to 28–41% of bacterial and 77–93% of fungal reads per size fraction. Samples were rarefied to 2,400 bacterial and 1,700 fungal reads, excluding two ITS samples (≥98% and 93% coverage; Chao and Jost 2012). Richness per million particles assumed cubic shape and average density (Perfect *et al*. 1992).

### Statistics

All analyses used R 4.6 (R Core Team 2026). Package versions were R 4.6.0, *iCAMP* 1.9.1, *vegan* 2.7.6, *mgcv* 1.9.4, *microeco* 2.2.0, *meconetcomp* 0.7.0, *phangorn* 2.12.1, *DECIPHER* 3.8.1, *phyloseq* 1.56.0, *poweRlaw* 1.0.0, and *ggplot2* 4.0.3 (all versions in renv.lock). Assembly and network analyses used 39 samples after quality control (32 µm: 3; 63 µm: 6; 125 µm: 7; 250 µm: 8; 500 µm: 10; 2000 µm: 5). Soil aggregate scaling analysis followed fragmentation theory (Turcotte 1986; Tyler and Wheatcraft 1992), defining the fractal dimension *D* as the exponent of the cumulative number of aggregates of diameter *d, N*(*d* ) *∝ d*^*-D*^. *D* was estimated from the log-log slope *m* of cumulative size-fraction mass *M* (*d* ) against *d*, fit as a linear mixed model with a random intercept per tree in *mgcv* (Wood 2017). Because mass scales with volume *d*^*3*^, *M* (*d* )=*d*^*3-D*^ and *D*=3 – *m*. The null *D*=3 indicates even mass across size fractions; values near 2.5 are typical (Perfect *et al*. 1996). The per-unit size distribution, the derivative of *N*(>*d* ) or *M* (<*d* ), has exponent *α*=*D* + 1, comparable to *α* in other complexity studies (Clauset *et al*. 2009). Power-law fits to aggregate size, richness, and network degree distributions were tested by Kolmogorov bootstrapping (99 simulations; 100 for degrees) and compared with exponential, log-normal, and Poisson fits by Vuong likelihood ratios in poweRlaw (Gillespie *et al*. 2015).

Following species–area scaling approaches, the exponent *z* was the log-log slope of richness per million aggregates against approximate aggregate surface area *a=πd*^*2*^ (Arrhenius 1921; Horner-Devine *et al*. 2004). Null expectations for *z* were derived by expressing size-fraction mass and richness as shares of each tree’s total, giving mass scaling *a*^*b*^*M* and richness scaling *a*^*b*^*S*. Under the null, mass scaling *b*_*M*_ is aggregate count, via *d ∝ a*^1/2^ scaling *a*^-*D*/2^, times mass per aggregate *a*^3/2^, yielding *a*^(3-*D*)/2^ and *b*_*M*_ =(3-*D*)/2. Per-aggregate richness, using the relativized richness-area slope *b*_*S*_ of class richness *a* ^*b*^ *S* divided by aggregate count *a*^*-D/2*^, scales as *a* ^*D* /2 + *b*^ *S*, so *z* ≈ *D*/2 + *b* _*S*_, with null *z*=*D*/2 if *b*_*S*_ =0 (equal richness across classes) and a second null, if richness tracks only mass (*b*_*S*_*=b*_*M*_ ), of *z* ≈ *D*/2 + (3 − *D*)/2=3/2. Mass scaling *b*M and richness scaling *b*S were compared with a linear mixed model of log share against log surface area, its interaction with source (soil mass, bacterial richness, or fungal richness), and tree as random intercept. Model fit is reported as adjusted *R*^2^ (*R*^2^adj) for linear models and deviance explained for GAMs, whose per-group smooths (by= factor) were not FDR-corrected.

Assembly processes were quantified with the phylogenetic bin-based null model *iCAMP* (Ning *et al*. 2020), which partitions heterogeneous and homogeneous selection, homogenizing dispersal, dispersal limitation, and drift (Vellend 2010; Nemergut *et al*. 2013; Stegen *et al*. 2013), with data in *phyloseq* (McMurdie and Holmes 2013) and *microeco* (Liu *et al*. 2021). Bacterial ASVs were placed on a neighbor-joining tree of a *DECIPHER* (Wright 2016) alignment built with *phangorn* (Schliep 2011). Because ITS aligns poorly across fungal lineages, fungal ASVs were placed on a hybrid taxonomy-constrained tree: ASVs were aligned with *DECIPHER* and joined by neighbor-joining within each family, families were joined along the UNITE taxonomy, and each backbone rank was placed at half the median Jukes-Cantor distance of 200 random pairwise-aligned ASV pairs first diverging at that rank, keeping branch lengths in substitutions per site. Bins had a phylogenetic distance threshold of 0.2 and minimum sizes of 24 (bacteria) and 12 (fungi) ASVs, with bMPD and Bray-Curtis-based confidence indices. Null models used 1000 randomizations, raised from 100 to resolve edge cases near the confidence cut-off (0.975), where turnover classifications otherwise shifted between runs, and all randomizations were seeded for reproducibility. Process proportions were modeled against log aggregate size with beta-family GAMs (*k* =5; Pedersen *et al*. 2019), checked with *gratia* (Simpson 2024). The same models were fit to process proportions within each major bacterial and fungal phylum. Community composition was ordinated by redundancy analysis (RDA) of Hellinger-transformed ASV relative abundances constrained by log aggregate size, and tested by RDA permutation test and by PERMANOVA on Bray-Curtis dissimilarities in *vegan* (Dixon 2003; Oksanen *et al*. 2026), with 999 permutations restricted within trees. Multivariate dispersion was compared among size fractions with PERMDISP (Anderson *et al*. 2006), as Bray-Curtis distance to each fraction’s spatial median (999 permutations within trees), and functional-group relative abundances were fitted onto the ordination with *envfit*.

Co-occurrence networks for bacteria, fungi, and both groups combined were built across all samples with *microeco* and *meconetcomp* (Liu *et al*. 2023) from ASVs in ≥3 samples, keeping FDR-corrected (Benjamini and Hochberg 1995) significant Spearman edges (*ρ*≥0.6; ≥80% stability over 100 subsamples) and fast-greedy modules (Clauset *et al*. 2004) in *igraph* (Csárdi *et al*. 2026), and then restricted per size fraction to the ASVs detected in that fraction, treating edges as associations rather than interactions (Carr *et al*. 2019). Module abundance (summed relative abundance of member ASVs; modules ≥10 ASVs, fungi ≥5) was tested against log size with GAMs including a tree random effect and with Spearman correlations, FDR-corrected within each network. Degree distributions were fit with the *poweRlaw* package method implemented in *microeco*. Robustness was natural connectivity relative to the intact network under progressive 10% random node removal (default 10 runs), modeled by tweedie GAM with removal fraction, log size, and their interaction. Other network properties were *z*-scored across size fractions and modeled against log size with GAMs, with *p* values FDR-corrected across properties and networks (*q*), and positive-negative edge ratios were computed.

Individual taxon responses to soil aggregation were measured with Spearman correlations between per-sample relative abundance and log aggregate size for each ASV found in ≥3 size fractions, pooling samples across trees (Carr *et al*. 2019), with FDR correction across ASVs within each domain. Phylum-level responses (phyla with ≥5 ASVs) were tested by comparing ASV correlations against zero with one-sample Wilcoxon signed-rank tests, FDR-corrected across phyla within each domain. The same test was repeated for named classes, orders, families, and genera with ≥5 ASVs, FDR-corrected within each rank. Broadly, other useful R packages included *tidyverse* (Wickham *et al*. 2023), and *ggpubr* (Kassambara 2023). Code assistance from *opus v5.5* (Anthropic 2026) was used for later revisions of figures and text, with checks and responsibility taken for output.

## Results

Soil mass and richness increased with aggregate size at notably different rates (**Fig. 1**). Cumulative soil mass scaled with sieve opening (*m*=1.4±0.053; *D*=1.6, *α*=2.6; *p*<0.01; **Fig. 1a**), below null (*D*=3) and typical (*D*=2.5) values, statistical fits were strong (*t* =26, dev. expl. 89%), and power-law fits were plausible in 11/18 trees, though log-normal fits were preferred in 16/18. Richness per million aggregates scaled similarly with surface area in bacteria (*z*=0.95±0.055) and fungi (*z*=1.0±0.051; *p*<0.01; **Fig. 1b**), with log-normal fits preferred in all samples. As shares of each tree’s total, soil mass rose steeply with area (*b*_*M*_ =0.62±0.031), fungal richness slightly (*b*_*S*_ =0.12±0.030), and bacterial richness not significantly (*p*=0.25; both differed from *b*_*M*_ : bacteria *t* =−11, fungi *t* =−8.9, *p*<0.01; **Fig. 1c**). Overall, the smallest aggregates held nearly as much richness as the largest, but notably less total mass.

**Fig. 1.**
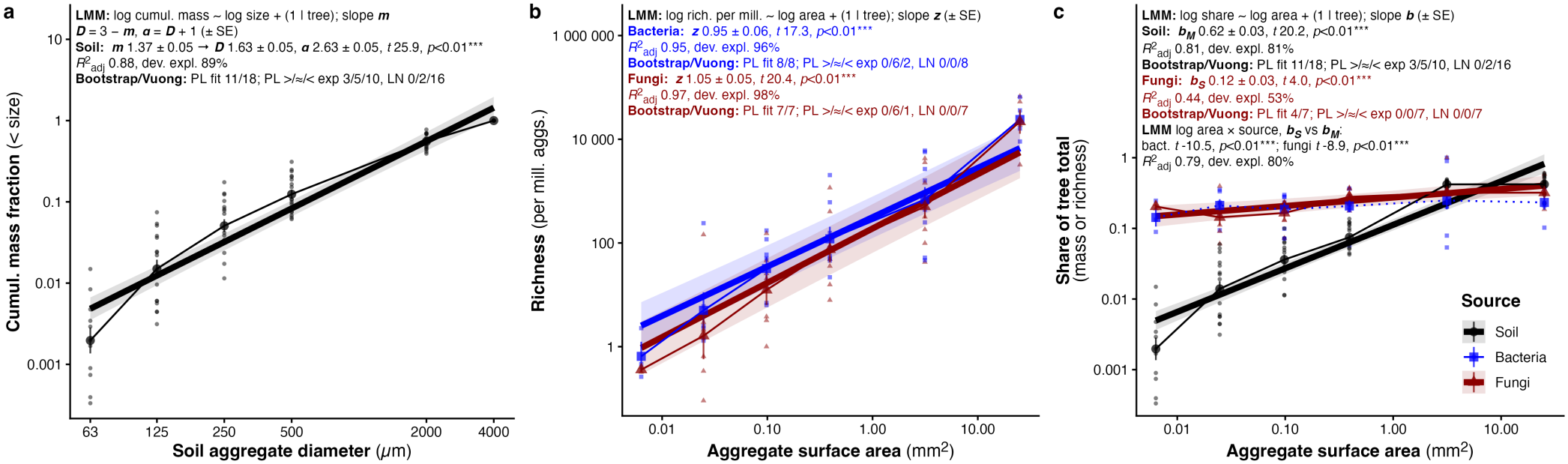
(**a**) Cumulative soil mass distribution finer than each soil aggregate diameter; (**b**) bacterial (blue, square) and fungal (red, triangle) richness per million soil aggregates plotted against soil aggregate fraction surface area; and (**c**) soil mass (black circles) and bacterial and fungal richness as shares of each tree’s total plotted against aggregate surface area. Small points: trees; large points: means±SE; lines and ribbons: log-log mixed-model fits±SE (dotted=n.s.). Annotations give slopes, *D, α*, and power-law, exponential and log-normal fit comparisons.

Composition varied with aggregate size in fungi (*F* =1.9, *R*^2^adj=0.023, *p*<0.01; *R*^2^=0.049, *p*=0.018) but not in bacteria (*F* =1.0, *p*=0.43; *R*^2^=0.027, *p*=0.49; **Fig. 2e,f**). Fungal communities were most similar at 125 µm, while bacterial communities maintained differences across soil aggregate sizes. Fungal composition aligned with parasites, plant pathogens, soil saprotrophs, and litter saprotrophs (*envfit r* ^2^=0.71, 0.63, 0.54, and 0.41), and bacterial composition with acetate and gelatin (*e.g*. N) degradation (*r* ^2^=0.38 and 0.35). Drift, dispersal limitation, and homogeneous selection varied significantly in fungi, while bacterial drift showed a weak trend (**Fig. 2a,b**). In bacteria, drift stayed at *ca*. 51–57% and only trended with size (*edf* =1.0, χ^2^=2.9, *p*=0.090), while dispersal limitation (*ca*. 22–26%) and homogeneous selection (*ca*. 12–20%) did not change significantly (**Fig. 2a**). In fungi, dispersal limitation (*edf* =2.6, χ^2^=70), drift (*edf* =1.0, χ^2^=14, *p*<0.01) and homogeneous selection (*edf* =2.5, χ^2^=15, *p*<0.01) varied significantly (**Fig. 2b**), where dispersal limitation rose from *ca*. 8.1% to 49% peaking at 2000 µm, drift fell from *ca*. 65% to 33%, and homogeneous selection peaked at *ca*. 36% at 125 µm. Heterogeneous selection and homogenizing dispersal remained consistently below 6%. Functional groups also shifted (**Fig. 2c,d**): aerobic chemoheterotrophic bacteria rose from *ca*. 9.6% to 24% and acetate oxidizers from *ca*. 6.5% to 13% (n.s., *p*≥0.49), while wood saprotrophic fungi rose from *ca*. 12% to 32% and soil saprotrophs fell from *ca*. 37% to 14% (both *p*=0.039).

**Fig. 2.**
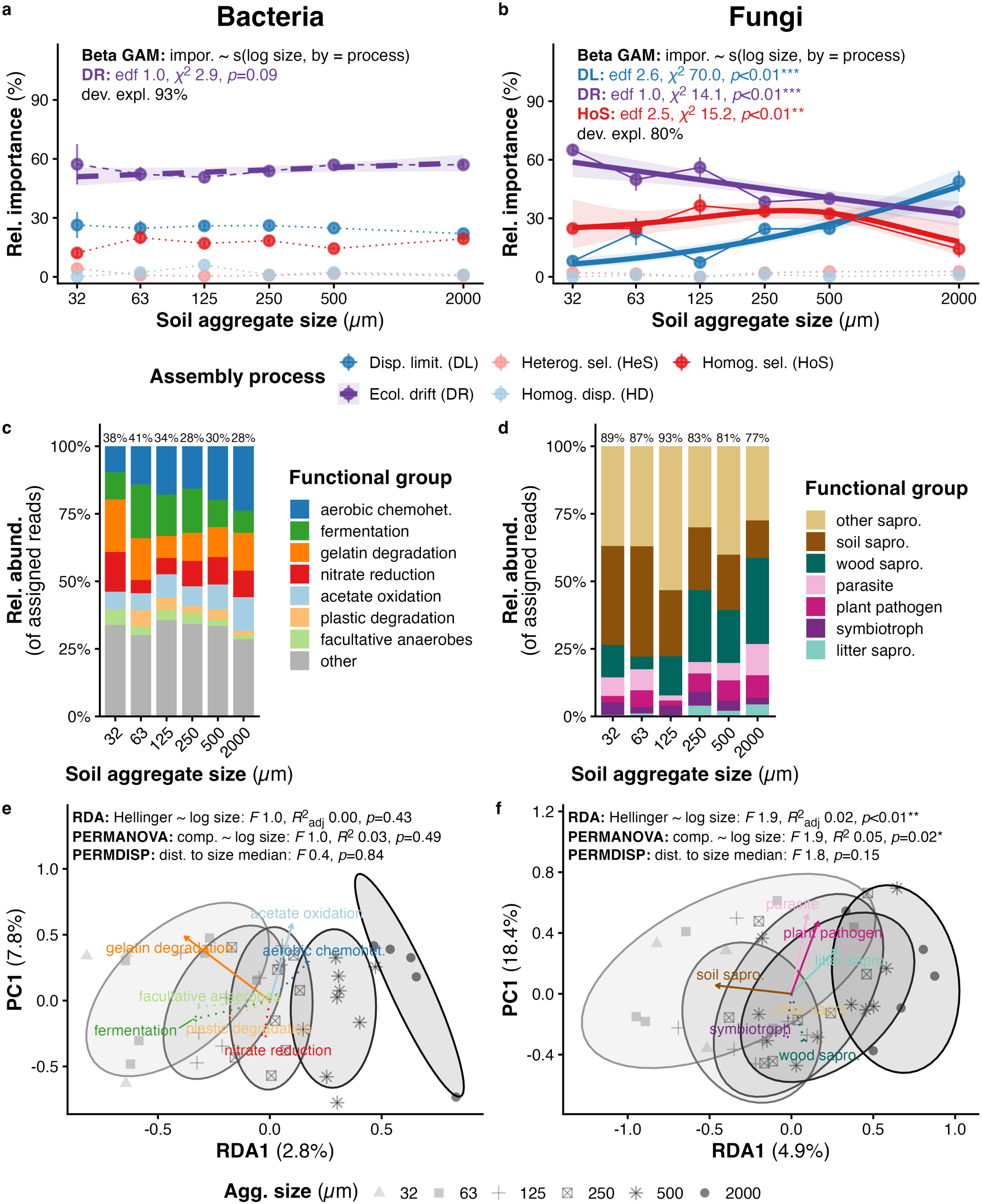
Relative influence of assembly processes (*iCAMP* ) for (**a**) bacteria and (**b**) fungi, showing means±SE and beta GAM fits (solid=significant, dashed=trending, dotted=n.s.). (**c**,**d**) Relative abundance of bacterial and fungal functional groups among assigned reads (% assigned above bars). (**e**,**f**) RDA ordinations of bacterial and fungal community composition constrained by log aggregate size (RDA1, the only constrained axis; PC1, the largest unconstrained axis), with *envfit* vectors for functional groups (solid=*p*<0.05, dashed=*p*<0.1, dotted=n.s.).

Community network node degree distributions were log-normal in all combined and fungal networks (except one), while bacterial networks were split (log-normal in three of six, equivalent fits in three of six), with power-law fits plausible in four of six (**Fig. 3d-f**). Robustness (relative connectivity after 50% node loss) peaked at 2000 µm in bacteria (*ca*. 0.48) but at 63 µm in fungi (*ca*. 0.43), and ranged *ca*. 0.33–0.41 in combined networks (**Fig. 3g-i**). Bacterial robustness varied significantly with size (*edf* =2.8, *F* =24; size × node loss *edf* =3.9, *F* =9.1; both *p*<0.01), with a local minimum at 500 µm, whereas in fungi, neither size nor its interaction with node loss was significant (*p*≥0.38). Among other network properties (**Fig. 3j-l**), only bacterial average path length varied significantly after FDR correction (*edf* =3.0, *F* =830, *q*=0.035), peaking near 500 µm. In combined networks, modularity, path length, and diameter rose and mean degree and centralization fell (*p*=0.021–0.038; *q*=0.080–0.092), and fungal diameter trended (*edf* =2.4, *F* =17, *p*=0.023, *q*=0.080). Among network modules, one cross-kingdom module led by Acidobacteriota and one fungal module led by Ascomycota increased with aggregate size (GAM *F* =10, *q*=0.028; Spearman *ρ*=0.46, *q*=0.021), echoing phylum-level responses. All significant network links were positive, except two fungal links (≤1.6%), between an *Aspergillus* ASV and a *Talaromyces* and an unclassified Rozellomycota ASV.

**Fig. 3.**
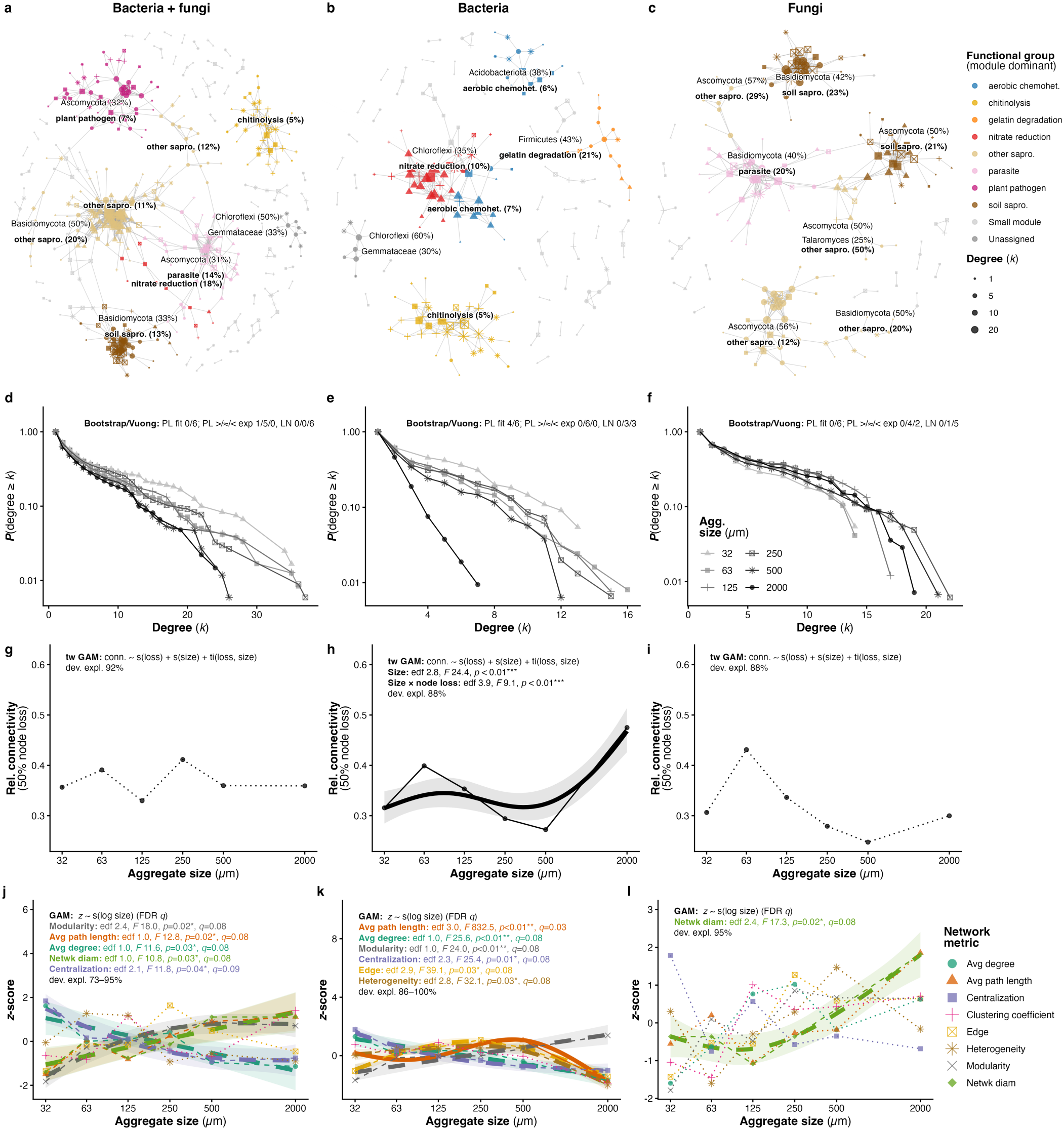
Co-occurrence networks of (**a**) combined bacteria and fungi, (**b**) bacteria, and (**c**) fungi across soil aggregate size fractions, with modules colored by dominant functional group (small modules grey). (**d-f**) Cumulative degree distributions per size fraction, with counts of fractions favoring log-normal over power-law fits; (**g-i**) robustness as relative connectivity after 50% node loss, with tweedie GAM fits (solid=significant, dotted=n.s.); (**j-l**) *z*-scores of network properties, with GAM fits and statistics for FDR *q*<0.10 (solid=significant, dashed=trending, dotted=n.s.).

Significant changes with soil aggregate size emerged at the phylum level, although ASV-level patterns remained inconsistent. Bacterial phyla Acidobacteriota (*ρ*=0.062, *q*=0.025) and Planctomycetota (*ρ*=0.054, *q*=0.030) increased with size (**Fig. 4a**), as did fungal phyla Basidiomycota (*ρ*=0.11) and Ascomycota (*ρ*=0.079; both *q*<0.01). Firmicutes alone decreased (*ρ*=−0.12, *q*<0.01), with a similar trend in Mucoromycota (*ρ*=−0.13, *q*=0.25). Proteobacteria, Methylomirabilota, Actinobacteriota, Myxococcota, Verrucomicrobiota, Chloroflexi, Mortierellomycota, Rozellomycota, Calcarisporiellomycota, and Chytridiomycota showed no significant responses. Below the phylum level, fungal responses persisted in classes Agaricomycetes, Sordariomycetes, and Dothideomycetes and orders Polyporales and Agaricales, and the bacterial Firmicutes decline in class Bacilli, while no family clearly responded (*q*≥0.11).

**Fig. 4.**
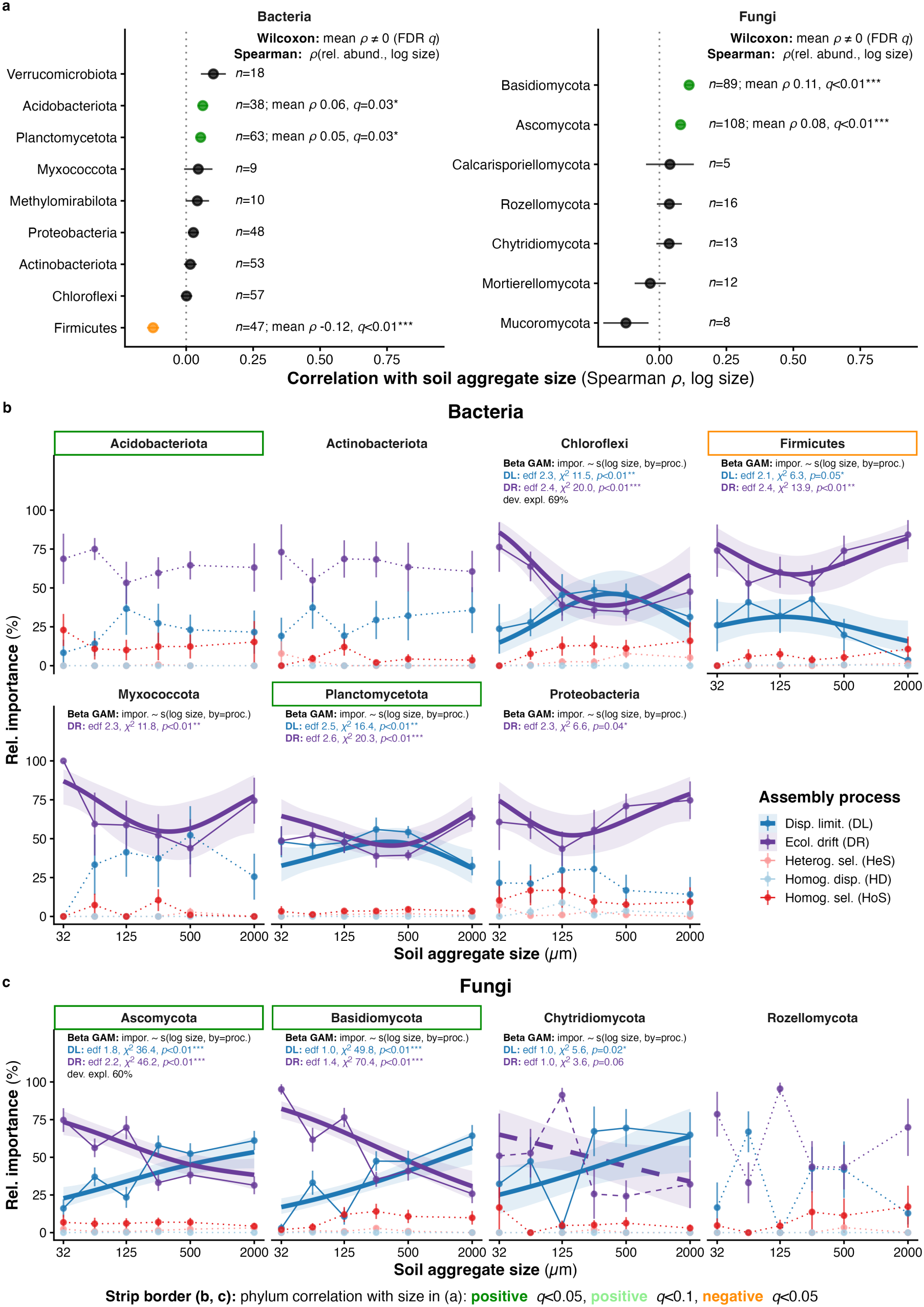
(**a**) Spearman *ρ* between ASV relative abundance and log aggregate size by bacterial and fungal phylum (phylum means±SE; *n*=ASVs per phylum); colors mark means differing from zero (Wilcoxon, FDR *q*; dark green=positive, *q*<0.05; light green=positive, *q*<0.1; orange=negative, *q*<0.05). (**b**,**c**) Assembly process influence (*iCAMP* ) in dominant bacterial and fungal phyla, with means±SE and beta GAM fits (solid=significant, dashed=trending, dotted=n.s.); strip borders follow (**a**).

Phylum-level community assembly processes were mostly dominated by drift followed by dispersal limitation, crossing at *ca*. 125-500 µm (**Fig. 4b,c**). In bacteria, dispersal limitation and drift both varied in Chloroflexi (*edf* =2.3, χ^2^=11; *edf* =2.4, χ^2^=20), Planctomycetota (*edf* =2.5, *p*<0.01; *edf* =2.6, *p*<0.01), and Firmicutes (*edf* =2.1, *p*=0.047; *edf* =2.4, *p*<0.01); only drift varied in Myxococcota (*edf* =2.3, *p*<0.01) and Proteobacteria (*edf* =2.3, *p*=0.041); and Acidobacteriota and Actinobacteriota showed no significant change. In fungi, drift declined and dispersal limitation rose in Ascomycota (*edf* =2.2; 1.8) and Basidiomycota (1.4; 1.0), and in Chytridiomycota dispersal limitation rose (1.0, *p*=0.018) while drift trended downward with aggregate size(1.0, *p*=0.060), and dispersal limitation dominated the largest sizes. Homogeneous selection was consistently minimal.

## Discussion

Overall, soil aggregates resembled partly connected patchy island habitats for microbes: richness increased with, but was more even across, aggregate surface area, and community assembly shifted from drift toward dispersal limitation in larger aggregates in fungi but not bacteria. Results did not support relatively more deterministic processes such as strong competition leading to net species loss in larger aggregates. Instead, soil aggregation shaped microbial biodiversity mainly via drift and dispersal limitation, followed by homogeneous selection, consistent with island biogeography and other soils (Grilli 2020; but see Bach *et al*. 2018; Wang *et al*. 2024), although additional processes likely matter (Vellend 2010), especially in speciose microbial communities. Overall, these results may help extend aggregate hierarchy theory (Tisdall and Oades 1982) from soil structure to microbial dynamics, suggesting that intermediate aggregates near the micro-/macro-aggregate boundary may act as critical clusters, with assembly and network structure changing more at intermediate sizes and above.

There are several ways through which soil aggregation accumulates microbial biodiversity. First, even with neutral interactions, richness should track aggregate surfaces (Wilpiszeski *et al*. 2019), and per million aggregates richness did scale near-linearly with surface area (**Fig. 1b**). However, if surface area were the only mechanism, richness would accumulate at nearly the same rate as soil mass. Instead, as shares of each tree’s total, richness accumulated far more slowly than soil mass, rising only slightly in fungi and not notably in bacteria (**Fig. 1c**), implying additional ecological mechanisms of biodiversity maintenance. In island biogeography terms, larger, hierarchically clustered aggregates (Tisdall and Oades 1982) may allow faster immigration relative to extinction, which future studies may be able to test using single-particle sequencing (Tan *et al*. 2022; Clark *et al*. 2023) and multi-gene approaches (Badia-i-Mompel *et al*. 2023). Similar bacterial and fungal accumulation rates also highlight similar likely fine-scale population distributions, the most conceptually parsimonious being the power law (Brown *et al*. 2002; Locey and Lennon 2016), although log-normal distribution functions often fit empirical data better. The slight rise in proportional fungal richness with size may reflect larger cells or positive interactions among fungi (Smith *et al*. 2018), including with bacteria (Frey-Klett et al. 2007; Nasslahsen *et al*. 2022) in the hyphosphere (See *et al*. 2022; Wang *et al*. 2024; Wang *et al*. 2025), although higher richness among smaller soil aggregate patches suggests that negative interactions may still predominate in joint co-occurring speciose soil microbial communities (Coyte *et al*. 2015). Future work that estimates scaling exponents, such as area (*z*) and size-distribution (*α*) exponents, for individual microbial populations, and models how they layer into community-level patterns, may help better reveal novel fundamental mechanisms of community assembly in soil aggregate-associated communities.

Interspecific metacommunity mechanisms may help explain why small aggregates held nearly as much richness as large ones (Treves *et al*. 2003). Bacterial colonies and fungal hyphae differ in spatial footprint (Orive *et al*. 2023), which should affect how their cross-domain interactions scale with aggregate size. Furthermore, dormancy (Lennon and Jones 2011; Rebelo *et al*. 2021) likely affects dispersal (Wisnoski *et al*. 2019; Locey *et al*. 2020), population resilience (Sorensen and Shade 2020), biodiversity maintenance (Jones and Lennon 2010), community stability (Qian and Akçay 2020), and microbial functional groups (Joergensen and Wichern 2018; Salazar *et al*. 2018), barring relic DNA (Carini *et al*. 2016). Viruses such as bacteriophages (Marsh and Wellington 1994; Ashelford *et al*. 2003) and mycoviruses (Talbot *et al*. 2014; Myers *et al*. 2020) also affect soil microbial community assembly (Braga *et al*. 2020), but their effects on community dynamics and biodiversity maintenance remain relatively understudied (Trubl et al. 2018). Despite common mutualisms (Cai *et al*. 2020), mobile genetic (Nair *et al*. 2019; Stewart *et al*. 2022; Hogle *et al*. 2023), and demographic dynamics (Abreu *et al*. 2019; De La Cruz Barron *et al*. 2023), antagonisms such as antibiotics (Seth and Taga 2014; Liao *et al*. 2020; Lopez and Wingreen 2022) can also limit richness, emerging spontaneously (Wang and Liu 2021) and yielding either bistability (Vet *et al*. 2020) or coexistence (Niehaus *et al*. 2019) via commensalisms (Pacheco *et al*. 2019).

Regarding composition, fungal but not bacterial communities shifted modestly with size (**Fig. 2e,f**), consistent with scale-dependent beta diversity (Martiny *et al*. 2011), functions (Waring *et al*. 2016), and assembly (Bier *et al*. 2022), but not with expected convergence among larger aggregates via strong spatial competition (Gude *et al*. 2020) and lower turnover among clustered particles (Rivett *et al*. 2021), consistent with more similar turnover between POM and MAOM than previously assumed (Cotrufo *et al*. 2019; Heckman *et al*. 2022). Instead, near-zero heterogeneous selection and rising fungal dispersal limitation (**Fig. 2b**; Stegen *et al*. 2013) suggest divergence among larger aggregates reflects limited dispersal more so than competition, barring unstable competition (Tabi *et al*. 2020), in contrast to more industrial agricultural soils where larger aggregates may be more environmentally filtered (Liao *et al*. 2022). Interestingly, fungal homogeneous selection peaked at intermediate sizes, where fungal communities were most similar (**Fig. 2b**), which may represent transitional coalescence between micro- and macro-aggregate-associated communities (Rillig *et al*. 2015). Smaller aggregates may hold relatively more dormant populations, either due to smaller nutrient pools or more spatial configurations (Borer *et al*. 2018), potentially favoring drift via priority effects (Kennedy and Bruns 2005; Debray *et al*. 2022; Dolinšek *et al*. 2022; Neumann *et al*. 2023), niche heterogeneity (Li *et al*. 2018; Muscarella *et al*. 2019; Finley *et al*. 2022), other tradeoffs (Manhart and Shakhnovich 2018; Yonatan *et al*. 2022; Ontiveros *et al*. 2023), and possibly face higher extinction rates, which is a central mechanism of island biogeography theory (MacArthur and Wilson 1963), but somewhat difficult to measure empirically (Newman 1996), including at soil aggregate-relevant scales.

Functional shifts were clearer in fungi, with wood saprotrophs rising and soil saprotrophs falling (**Fig. 2d**) as POM accumulates in macro-aggregates (Lavallee *et al*. 2020), whereas bacterial groups did not change significantly despite expected hypoxic and resource gradients (Sexstone *et al*. 1985; Liao *et al*. 2022). Below phylum, the fungal increase was carried by wood-decay orders Polyporales and Agaricales and the Firmicutes decline by class Bacilli, including trending *Bacillus* and *Paenibacillus*, possibly reflecting endospore dormancy among smaller aggregates. Chloroflexi showed no abundance response, though its dispersal limitation and drift varied with size (**Fig. 4b**), despite including oligotrophic lineages (Narsing Rao *et al*. 2022). The trending Mucoromycota decline may reflect macro-aggregate heterogeneity (Lehmann *et al*. 2019) despite expected detection in these lower pH soils (Luo *et al*. 2023). Overall, assembly across phylum members was also often consistent in curvature, where drift and dispersal limitation showed opposing minima and maxima at *ca*. 250 µm, with dispersal limitation replacing drift (**Fig. 4b,c**), further supporting 250 µm as a critical cluster size during soil aggregation for both physical (Six *et al*. 2000; Six *et al*. 2004) and ultimately biological and eco-evolutionary processes as well (Crawford *et al*. 2005). Over longer times, aggregates may act as evolutionary incubators (Rillig *et al*. 2017) aiding diversification (Vellend *et al*. 2014) and speciation (Nemergut *et al*. 2013), potentially more for bacteria than fungi given current genetic diversity (Hug *et al*. 2016; James *et al*. 2020) reflecting origins and genetic complexity (Berbee and Taylor 2010; Grossart *et al*. 2016) that can limit adaptation (Scheuerl *et al*. 2020) via negative epistasis (Khan *et al*. 2011; Porse *et al*. 2020; Taylor *et al*. 2021).

Co-occurrence network results broadly support positive feedbacks between soil physical and microbial dynamics. Degree distributions were mostly log-normal, especially in combined and fungal networks, which may reflect saturating connections among partitioned populations. Additionally, network complexity somewhat contrasted patterns in industrial agricultural soils (Liao *et al*. 2022), but bacterial network robustness also increased to peak at 2000 µm, where macro-aggregates accumulate POM and stabilize micro-aggregates (Stamati *et al*. 2013). Peak bacterial robustness among larger aggregates may reflect cross-feeding and co-metabolism of diverse byproducts, consistent with rising trends of aerobic chemoheterotrophs and acetate oxidizers with soil aggregate size (**Fig. 2c**) (Lozano *et al*. 2019). Combined networks also tended to become more modular, with longer average path lengths and larger diameters, such as at intermediate soil aggregate sizes, while mean degree and centralization fell with aggregate size (**Fig. 3h,k**), pointing toward larger aggregates partitioning associations into looser, more separated modules. These results, together with the previous bimodal drift-to-dispersal limitation patterns at intermediate soil aggregate sizes *e.g*. 250 µm (Fig. 4b), may signal that intermediate aggregates act as critical clusters within the physical aggregate hierarchy, where intermediate sizes bridge together micro- and macro-aggregate eco-evolutionary processes.

Ultimately, connecting these intermediate-size network dynamics, rising robustness, and bimodal phylum-level assembly to aggregate hierarchy theory may broaden it into a holistic framework where critical clusters link soil structure to microbial community dynamics. While results support island biogeography (MacArthur and Wilson 1963) and microbial syntheses (Locey and Lennon 2016), hyper-diverse soils may additionally integrate less-explored intransitive (Soliveres et al. 2015; Lozano *et al*. 2019) yet stable (Serván *et al*. 2018) loops, higher-order interactions (Morin *et al*. 2022), including with higher invertebrate trophic levels (Sprunger 2015; Erktan *et al*. 2020; Martin and Sprunger 2021; Hannula *et al*. 2023) to explain biodiversity (Bairey *et al*. 2016) and functions (Albrecht *et al*. 2021). Soil type may also matter, as coarse-textured soils may show weaker self-similarity than finer-textured soils or soils with higher organic matter, which may have more micro-aggregates within macro-aggregates, and thus may predict weaker or stronger drift effects, depending on some fine-scale factors such as group selection (Jansen 2011). In conclusion, drift, dispersal limitation, and homogeneous selection affect soil microbial groups differently across aggregates, helping extend island biogeography to soil micro-habitats, and suggesting that sustainable land management that improves soil aggregate and/or pore structure, not just chemical fertility, may support microbial and food web biodiversity and limit degradation.

## Acknowledgements

Thanks to Rackham International Research Award and Rackham Merit Fellowship for funding, local agroforest workers for land stewardship, and university colleagues in the Vandermeer and Perfecto labs, department, and Integrated Training in Microbial Systems program for early discussions and feedback.

## Notes

### Competing Interest Statement

The authors have declared no competing interest.

## References

Abarenkov, K., R.H. Nilsson, K.-H. Larsson, et al. 2010. The UNITE database for molecular [ID] of fungi – recent updates and future perspectives. New Phytol. 186 (2).

Abarenkov, K., A. Zirk, T. Piirmann, et al. 2022. UNITE general FASTA release for eukaryotes. UNITE Community.

Abreu, C.I., J. Friedman, V.L. Andersen Woltz, et al. 2019. Mortality causes universal changes in microbial community composition. Nat. Commun. 10 (1).

Albrecht, J., M.K. Peters, J.N. Becker, et al. 2021. Species richness is more important for ecosystem functioning than species turnover [with elevation]. Nat. Ecol. Evol. 5 (12).

Allen, B., J. Gore, and M.A. Nowak. 2013. Spatial dilemmas of diffusible public goods. eLife 2. Allesina, S., and J.M. Levine. 2011. A competitive network theory of species diversity. PNAS 108 (14).

Allison, S.D. 2005. Cheaters, diffusion and nutrients constrain decomposition by microbial enzymes in spatially structured environments. Ecol. Lett. 8 (6).

Allison, S.D., and J.B.H. Martiny. 2008. Resistance, resilience, and redundancy in microbial communities. PNAS 105 (Suppl. 1).

Anderson, M.J., K.E. Ellingsen, and B.H. McArdle. 2006. Multivariate dispersion as a measure of beta diversity. Ecol. Lett. 9 (6).

Anthony, M.A., S.F. Bender, and M.G.A. van der Heijden. 2023. Enumerating soil biodiversity. PNAS 120 (33).

Anthropic. 2026. Claude Opus 5.5 [large language model], claude-opus-5-5. Anthropic, San Francisco, CA, USA. anthropic.com.

Argiroff, W.A., D.R. Zak, P.T. Pellitier, et al. 2022. Decay by ectomycorrhizal fungi couples soil organic matter to nitrogen availability. Edited Marc-André Selosse. Ecol. Lett. 25 (2).

Arrhenius, O. 1921. Species and area. J. Ecol. 9 (1).

Ashelford, K.E., M.J. Day, and J.C. Fry. 2003. Elevated abundance of bacteriophage infecting bacteria in soil. Appl. Environ. Microbiol. 69 (1).

Averill, C., M.A. Anthony, P. Baldrian, et al. 2022. Defending Earth’s terrestrial microbiome. Nat. Microbiol., October.

Bach, E.M., R.J. Williams, S.K. Hargreaves, et al. 2018. Greatest soil microbial diversity found in micro-habitats. Soil Biol. Biochem. 118.

Badia-i-Mompel, P., L. Wessels, S. Müller-Dott, et al. 2023. Gene regulatory network inference in the era of single-cell multi-omics. Nat. Rev. Genet., June.

Bahram, M., F. Hildebrand, S.K. Forslund, et al. 2018. Structure and function of the global topsoil microbiome. Nature 560 (7717).

Bahram, M., K.G. Peay, and L. Tedersoo. 2015. Local-scale biogeography and spatiotemporal variability in communities of mycorrhizal fungi. New Phytol. 205 (4).

Bairey, E., E.D. Kelsic, and R. Kishony. 2016. High-order species interactions shape ecosystem diversity. Nat. Commun. 7.

Baldrian, P., L. Bell-Dereske, C. Lepinay, et al. 2022. Fungal communities in soils under global change. Stud. Mycol.

Barabás, G., R. D’Andrea, and S.M. Stump. 2018. Chesson’s coexistence theory. Ecol. Monogr. 88 (3).

Beaudette, D., J. Skovlin, S. Roecker, and A. Brown. 2026. soilDB: soil database interface. R package version 2.9.2. CRAN.R-project.org/package=soilDB.

Benjamini, Y., and Y. Hochberg. 1995. Controlling the false discovery rate: a practical and powerful approach to multiple testing. J. R. Stat. Soc. B 57 (1).

Berbee, M.L., and J.W. Taylor. 2010. Dating the molecular clock in fungi – how close are we? Fungal Biol. Rev. 24 (1-2).

Bier, R.L., M. Vass, A.J. Székely, et al. 2022. Ecosystem size-induced environmental fluctuations affect the temporal dynamics of community assembly []. ISME J. 16 (12).

Blaser, M.J., Z.G. Cardon, M.K. Cho, et al. 2016. Toward a predictive understanding of Earth’s microbiomes to address 21st century challenges. mBio 7 (3).

Borer, B., R. Tecon, and D. Or. 2018. Spatial organization of bacterial populations in response to oxygen and carbon counter-gradients in pore networks. Nat. Commun. 9 (1).

Braga, L.P.P., A. Spor, W. Kot, et al. 2020. Impact of phages on soil bacterial communities and nitrogen availability under different assembly scenarios. Microbiome 8 (1).

Brown, J.H., V.K. Gupta, B.-L. Li, et al. 2002. The fractal nature of nature: power laws, ecological complexity and biodiversity. Philos. Trans. R. Soc. B 357 (1421).

Cai, W., J. Snyder, A. Hastings, et al. 2020. Mutualistic networks emerging from adaptive niche-based interactions. Nat. Commun. 11 (1).

Callahan, B. 2018. Silva taxonomic training data formatted for DADA2 (SILVA v132). Zenodo.

Callahan, B.J., P.J. Mcmurdie, and S.P. Holmes. 2017. Exact sequence variants should replace operational taxonomic units in marker-gene data analysis. ISME J. 11 (12).

Callahan, B.J., P.J. McMurdie, M.J. Rosen, et al. 2016. DADA2: high-resolution sample inference from Illumina amplicon data. Nat. Methods 13 (7).

Caporaso, J.G., C.L. Lauber, W.A. Walters, et al. 2012. Ultra-high-throughput microbial community analysis on the Illumina HiSeq and MiSeq platforms. ISME J. 6 (8).

Carini, P., P.J. Marsden, J.W. Leff, et al. 2016. Relic DNA is abundant in soil and obscures estimates of soil microbial diversity. Nat. Microbiol. 2.

Carr, A., C. Diener, N.S. Baliga, et al. 2019. Use and abuse of correlation analyses in microbial ecology. ISME J. 13 (11).

Carson, J.K., V. Gonzalez-Quiñones, D.V. Murphy, et al. 2010. Low pore connectivity increases bacterial diversity in soil. Appl. Environ. Microbiol. 76 (12)

Chao, A., and L. Jost. 2012. Coverage-based rarefaction and extrapolation: standardizing samples by completeness rather than size. Ecology 93 (12).

Chase, J.M., L. Gooriah, F. May, et al. 2019. A framework for disentangling ecological mechanisms underlying the island species–area relationship. Front. Biogeogr. 11 (1).

Chase, J.M., and J.A. Myers. 2011. Disentangling the importance of ecological niches from stochastic processes across scales. Philos. Trans. R. Soc. B 366 (1576).

Chen, J., X. Liu, J. Zheng, et al. 2013. Biochar soil amendment increased bacterial but decreased fungal gene abundance with shifts in community structure in a slightly acid rice paddy from southwest China. Appl. Soil Ecol. 71 (September).

Chesson, P. 2000. Mechanisms of maintenance of species diversity. Annu. Rev. Ecol. Syst. 31.

Clark, I.C., K.M. Fontanez, R.H. Meltzer, et al. 2023. Microfluidics-free single-cell genomics with templated emulsification. Nat. Biotechnol., March.

Clauset, A., C.R. Shalizi, and M.E.J. Newman. 2009. Power-law distributions in empirical data. SIAM Rev. 51 (4).

Clauset, A., M.E.J. Newman, and C. Moore. 2004. Finding community structure in very large networks. Phys. Rev. E 70.

Cotrufo, M.F., M.G. Ranalli, M.L. Haddix, et al. 2019. Soil carbon storage informed by particulate and mineral-associated organic matter. Nat. Geosci. 12 (12).

Coyte, K.Z., J. Schluter, and K.R. Foster. 2015. The ecology of the microbiome: networks, competition, and stability. Science 350 (6261).

Crawford, J.W., J.A. Harris, K. Ritz, et al. 2005. Towards an evolutionary ecology of life in soil. Trends Ecol. Evol. 20 (2).

Crowther, T.W., J. van den Hoogen, J. Wan, et al. 2019. The global soil community and its influence on biogeochemistry. Science 365 (6455).

Csárdi, G., T. Nepusz, V. Traag, et al. 2026. igraph: network analysis and visualization in R, v2.3.2.

Dal Co, A., S. van Vliet, D.J. Kiviet, et al. 2020. Short-range interactions govern the dynamics and functions of microbial communities. Nat. Ecol. Evol. 4 (3).

De La Cruz Barron, M., E. Van Velzen, U. Klümper, et al. 2023. Shifts from cooperative to [individual] predation defense determine microbial predator-prey dynamics. ISME J. 17 (5).

DeAngelis, K.M., S.E. Lindow, and M.K. Firestone. 2008. Bacterial quorum sensing and nitrogen cycling in rhizosphere soil. FEMS Microbiol. Ecol. 66 (2).

Debray, R., R.A. Herbert, A.L. Jaffe, et al. 2022. Priority effects in microbiome assembly. Nat. Rev. Microbiol. 20 (2).

Dechesne, A., G. Wang, G. Gülez, et al. 2010. Hydration-controlled bacterial motility and dispersal on surfaces. PNAS 107 (32).

Dini-Andreote, F., J.C. Stegen, J.D. van Elsas, et al. 2015. Disentangling mechanisms that mediate the balance between stochastic and deterministic processes in microbial succession. PNAS.

Dixon, P. 2003. VEGAN, a package of R functions for community ecology. J. Veg. Sci. 14 (6).

Dolinšek, J., J. Ramoneda, and D.R. Johnson. 2022. Initial community composition determines the long-term dynamics of a microbial cross-feeding interaction by modulating niche availability. ISME Commun. 2 (1).

Dong, M., G.A. Kowalchuk, H. Liu, et al. 2021. Microbial community assembly in soil aggregates: a dynamic interplay of stochastic and deterministic processes. Appl. Soil Ecol. 163.

Dufresne, Y., F. Lejzerowicz, L.A. Perret-Gentil, et al. 2019. SLIM: a flexible web application for the reproducible processing of environmental DNA metabarcoding data. BMC Bioinform. 20 (1).

Erktan, A., M.C. Rillig, A. Carminati, et al. 2020. Protists and Collembola alter microbial community, C dynamics and soil agg. in simple consumer - prey sys. Biogeosciences 17 (20).

Escalas, A., F.S. Paula, F. Guilhaumon, et al. 2022. Macroecological distributions of gene variants highlight the functional organization of soil microbial systems. ISME J. 16 (3).

Evans, S., J.B.H. Martiny, and S.D. Allison. 2017. Effects of dispersal and selection on stochastic assembly in microbial communities. ISME J. 11 (1).

Fick, S.E., and R.J. Hijmans. 2017. WorldClim 2: new 1-km spatial resolution climate surfaces for global land areas. Int. J. Climatol. 37 (12).

Finley, B.K., R.L. Mau, M. Hayer, et al. 2022. Soil minerals affect taxon-specific bacterial growth. ISME J. 16 (5).

Foster, K.R., and T. Bell. 2012. Competition, not cooperation, dominates interactions among culturable microbial species. Curr. Biol. 22 (19).

Frey-Klett, P., J. Garbaye, and M. Tarkka. 2007. The mycorrhiza helper bacteria revisited. New Phytol. 176 (1).

Galiana, N., M. Lurgi, V.A.G. Bastazini, et al. 2022. Ecological network complexity scales with area. Nat. Ecol. Evol. 6 (3).

Gallien, L., N.E. Zimmermann, J.M. Levine, et al. 2017. The effects of intransitive competition on coexistence. Edited Tim Wootton. Ecol. Lett. 20 (7).

Gibbs, T., S.A. Levin, and J.M. Levine. 2022. Coexistence in diverse communities with higher-order interactions. PNAS 119 (43).

Gillespie, C.S. 2015. Fitting heavy tailed distributions: the poweRlaw package. J. Stat. Softw. 64 (2).

Glassman, S.I., K.C. Lubetkin, J.A. Chung, et al. 2017. The theory of island biogeography applies to ectomycorrhizal fungi in subalpine tree islands at a fine scale. Ecosphere 8 (2).

Glassman, S.I., C. Weihe, J. Li, et al. 2018. Decomposition responses to climate depend on microbial community composition. PNAS 115 (47).

Glöckner, F.O., P. Yilmaz, C. Quast, et al. 2017. 25 years of serving the community with ribosomal RNA gene reference databases and tools. J. Biotechnol. 261 (November).

Gore, J., H. Youk, and A. van Oudenaarden. 2009. Snowdrift game dynamics and facultative cheating in yeast. Nature 459 (7244).

Grilli, J. 2020. Macroecological laws describe variation and diversity in microbial communities. Nat. Commun. 11 (1).

Grossart, H.-P., C. Wurzbacher, T.Y. James, et al. 2016. Dark matter fungi in aquatic ecosystems demands reappraisal of phylogeny & ecology of zoosporic fungi. Fung Ecol. 19.

Gude, S., E. Pinçe, K.M. Taute, et al. 2020. Bacterial coexistence driven by motility and spatial competition. Nature 578 (7796).

Guerra, V., L. Beule, E. Lehtsaar, et al. 2020. Improved protocol for DNA extraction from subsoils using phosphate lysis buffer. Microorganisms 8 (4).

Haddad, N.M., L.A. Brudvig, J. Clobert, et al. 2015. Habitat fragmentation and its lasting impact on Earth’s ecosystems. Sci. Adv. 1 (2).

Hajian-Forooshani, Z., L. Schmitt, N. Medina, et al. 2020. Trophic-specific responses to migration in empirical metacommunities. Oikos 129.

Hannula, S.E., R. Jongen, and E. Morriën. 2023. Grazing by collembola controls fungal induced soil aggregation. Fungal Ecol. 65.

Hanson, C.A., J.A. Fuhrman, M.C. Horner-Devine, et al. 2012. Beyond biogeographic patterns: processes shaping the microbial landscape. Nat. Rev. Microbiol. 10 (7).

Harte, J., E. Conlisk, A. Ostling, et al. 2005. A theory of spatial structure in ecological communities at multiple spatial scales. Ecol. Monogr. 75 (2).

Hawlena, H. 2022. Coexistence research [needs] interdisciplinary comm. Ecol. Evol. 12 (5).

Heckman, K., C.E. Hicks Pries, C.R. Lawrence, et al. 2022. Beyond bulk: density fractions explain heterogeneity in global soil carbon abundance and persistence. Glob. Change Biol. 28 (3).

Heilmann, S., S. Krishna, and B. Kerr. 2015. Why do bacteria regulate public goods by quorum sensing?–how the shapes of cost and benefit functions determine the form of optimal regulation. Front. Microbiol. 6 (July).

Hijmans, R.J. 2026. geodata: access geographic data. R package version 0.6-9.

HilleRisLambers, J., P.B. Adler, W.S. Harpole, et al. 2012. Rethinking community assembly through the lens of coexistence theory. Annu. Rev. Ecol. Evol. Syst. 43 (1).

Högberg, M.N., U. Skyllberg, P. Högberg, et al. 2020. Does ectomycorrhiza have a universal key role in the formation of soil organic matter in boreal forests? SBB. 140.

Hogle, S.L., L. Ruusulehto, J. Cairns, et al. 2023. Localized coevolution between microbial predator and prey alters community-wide gene expression and ecosystem function. ISME J. 17 (4).

Hopf, F.A., and F.W. Hopf. 1985. The role of the Allee effect in species packing. Theor. Popul. Biol. 27 (1).

Horner-Devine, M.C., M. Lage, J.B. Hughes, et al. 2004. A taxa–area relationship for bacteria. Nature 432 (7018).

Horner-Devine, M.C., J.M. Silver, M.A. Leibold, et al. 2007. A comparison of taxon co-occurrence patterns for macro- and microorganisms. Ecology 88 (6).

Hug, L.A., B.J. Baker, K. Anantharaman, et al. 2016. A new view of the tree of life. Nat. Microbiol.

Jackson, D., D. Allen, I. Perfecto, et al. 2014. Self-organization of background habitat determines the nature of population spatial structure. Oikos 123 (6).

James, T.Y., J.E. Stajich, C.T. Hittinger, et al. 2020. Toward a fully resolved fungal tree of life. Annu. Rev. Microbiol. 74 (1).

Jansen, V.A.A. 2011. On kin and group selection, and the haystack model. In The Mathematics of Darwin’s Legacy, edited by Fabio A. C. C. Chalub and José Francisco Rodrigues, 139–57. Basel: Springer Basel.

Jansson, J.K., and K.S. Hofmockel. 2020. Soil microbiomes and climate change. Nat. Rev. Microbiol. 18 (1).

Janzen, D.H. 1973. Dissolution of mutualism between Cecropia and its Azteca ants. Biotropica 5 (1).

Joergensen, R.G., and F. Wichern. 2018. Alive and kicking: why dormant soil microorganisms matter. Soil Biol. Biochem. 116. Jones, S.E., and J.T. Lennon. 2010. Dormancy contributes to the maintenance of microbial diversity. PNAS 107 (13).

Kassambara, A. 2023. Ggpubr: ggplot2 based publication ready plots.

Kennedy, P.G., and T.D. Bruns. 2005. Priority effects determine the outcome of ectomycorrhizal competition between two Rhizopogon species colonizing Pinus muricata seedlings. New Phytol. 166 (2).

Kerr, B., M.A. Riley, M.W. Feldman, et al. 2002. Local dispersal promotes biodiversity in a real-life game of rock–paper–scissors. Nature 418 (6894).

Khan, A.I., D.M. Dinh, D. Schneider, et al. 2011. Negative epistasis between beneficial mutations in an evolving bacterial population. Science 332 (6034).

Kiers, E.T., and R.F. Denison. 2008. Sanctions, cooperation, and the stability of plant-rhizosphere mutualisms. Annu. Rev. Ecol. Evol. Syst. 39.

Kiers, E.T., M. Duhamel, Y. Beesetty, et al. 2011. Reciprocal rewards stabilize cooperation in the mycorrhizal symbiosis. Science 333 (6044).

Kinnunen, M., A. Dechesne, H.-J. Albrechtsen, et al. 2018. Stochastic processes govern invasion success in microbial communities when the invader is phylogenetically close to resident bacteria. ISME J. 12 (11).

Koestel, J., A. Dathe, T.H. Skaggs, et al. 2018. Estimating the permeability of naturally structured soil from percolation theory and pore space characteristics imaged by X-ray. Water Resour. Res. 54 (11).

Kozich, J.J., S.L. Westcott, N.T. Baxter, et al. 2013. Development of a dual-index sequencing strategy and curation pipeline for analyzing amplicon sequence data on the Miseq Illumina sequencing platform. Appl. Environ. Microbiol. 79 (17).

Kravchenko, A.N., W.C. Negassa, A.K. Guber, et al. 2015. Protection of soil carbon within macro-aggregates depends on intra-aggregate pore characteristics. Sci. Rep. 5.

Kravchenko, A.N., A.K. Guber, B.S. Razavi, et al. 2019a. Microbial spatial footprint as a driver of soil carbon stabilization. Nat. Commun. 10 (1).

Kravchenko, A., W. Otten, P. Garnier, et al. 2019b. Soil aggregates as biogeochemical reactors: not a way forward in the research on soil–atmosphere exchange of greenhouse gases. Glob. Change Biol. 25 (7).

Lacroix, E.M., M. Aeppli, K. Boye, et al. 2023. Consider the anoxic microsite: acknowledging and appreciating spatiotemporal redox heterogeneity in soils and sediments. ACS Earth Space Chem. 7 (9).

Lavallee, J.M., J.L. Soong, and M.F. Cotrufo. 2020. Conceptualizing soil organic matter into particulate and mineral-associated forms to address global change in the 21st century. Glob. Change Biol. 26 (1).

Lehmann, A., W. Zheng, M. Ryo, et al. 2019. Fungal traits important for soil aggregation. Front. Microbiol. 10.

Leibold, M.A., M. Holyoak, N. Mouquet, et al. 2004. The metacommunity concept: a framework for multi-scale community ecology. Ecol. Lett. 7 (7).

Leibold, M.A., F.J. Rudolph, F.G. Blanchet, et al. 2022. The internal structure of metacommunities. Oikos 2022 (1).

Lennon, J.T., and S.E. Jones. 2011. Microbial seed banks: the ecological and evolutionary implications of dormancy. Nat. Rev. Microbiol. 9 (2).

Levin, S.A. 1992. The problem of pattern and scale in ecology: the Robert H. MacArthur Award Lecture. Ecology 73 (6).

Levine, J.M. 2000. Species diversity and biological invasions: relating local process to community pattern. Science 288 (5467).

Levine, J.M., J. Bascompte, P.B. Adler, et al. 2017. Beyond pairwise mechanisms of species coexistence in complex communities. Nature 546 (7656).

Levins, R. 1969. Some demographic and genetic consequences of environmental heterogeneity for biological control. Bull. Entomol. Soc. Am. 15 (3).

Li, F., C. Xue, P. Qiu, et al. 2018. Soil aggregate size mediates the responses of microbial communities to crop rotation. Eur. J. Soil Biol. 88.

Li, K., J.H. Vandermeer, I. Perfecto, et al. 2016. Disentangling endogenous versus exogenous pattern formation in spatial ecology : a case study of the ant Azteca sericeasur in southern Mexico.

Liao, C., T. Wang, S. Maslov, et al. 2020. Modeling microbial cross-feeding at intermediate scale portrays community dynamics and species coexistence. Edited Jacopo Grilli. PLoS Comput. Biol. 16 (8).

Liao, H., X. Hao, Y. Zhang, et al. 2022. Soil aggregate modulates microbial ecological adaptations and community assemblies in agricultural soils. Soil Biol. Biochem. 172.

Liu, C., C. Li, Y. Jiang, et al. 2023. A guide for comparing microbial co-occurrence networks. iMeta 2.

Liu, C., Y. Cui, X. Li, et al. 2021. Microeco: an R package for data mining in microbial community ecology. FEMS Microbiol. Ecol. 97 (2).

Liu, X., D. Bearup, and J. Liao. 2022. Metacommunity robustness to invasion in mutualistic and antagonistic networks. Ecol. Model. 468 (June).

Locey, K.J., M.E. Muscarella, M.L. Larsen, et al. 2020. Dormancy dampens the microbial distance–decay relationship. Philos. Trans. R. Soc. B 375 (1798).

Locey, K.J., and J.T. Lennon. 2016. Scaling laws predict global microbial diversity. PNAS 113 (21).

Longmeyer, J., N. Dahal, N. Medina, et al. 2026. Ground-nesting ants as engineers of microbial landscapes. Myrmecol. News 36.

Lopez, J.G., and N.S. Wingreen. 2022. Noisy metabolism can promote microbial cross-feeding. eLife 11 (April).

Loreau, M., N. Mouquet, and R.D. Holt. 2003. Meta-ecosystems: a theoretical framework for a spatial ecosystem ecology. Ecol. Lett. 6 (8).

Louca, S., L.W. Parfrey, and M. Doebeli. 2016. Decoupling function and taxonomy in the global ocean microbiome. Science 353 (6305).

Lozano, G.L., J.I. Bravo, M.F. Garavito Diago, et al. 2019. Introducing THOR, a model microbiome for genetic dissection of community behavior. mBio 10 (2).

Luo, J., E. Walsh, G. Groben, et al. 2023. Larger presence of ectomycorrhizae detected from pygmy pine ecotype in the fire-frequent pine barrens ecosystem. Mycologia 115 (5).

Lücking, R., M.C. Aime, B. Robbertse, et al. 2020. Unambiguous identification of fungi: where do we stand and how accurate and precise is fungal DNA barcoding? IMA Fungus 11 (1).

MacArthur, R.H., and E.O. Wilson. 1963. An equilibrium theory of insular zoogeography. Evolution 17 (4).

Manhart, M., and E.I. Shakhnovich. 2018. Growth tradeoffs produce complex microbial communities on a single limiting resource. Nat. Commun. 9 (1).

Marcon, E., and B. Hérault. 2015. entropart: an R package to measure and partition diversity. J. Stat. Softw. 67 (8).

Marsh, P., and E.M.H. Wellington. 1994. Phage-host interactions in soil. FEMS Microbiol. Ecol. 15 (1-2).

Martin, M. 2011. Cutadapt removes adapter sequences from high-throughput sequencing reads. EMBnet.journal.

Martin, T., and C.D. Sprunger. 2021. A meta-analysis of nematode community composition across soil aggregates: implications for soil [C] dynamics. Appl. Soil Ecol. 168.

Martiny, J.B.H., J.A. Eisen, K. Penn, et al. 2011. Drivers of bacterial β-diversity depend on spatial scale. PNAS 108 (19).

Martiny, J.B.H., B.J.M. Bohannan, J.H. Brown, et al. 2006. Microbial biogeography: putting microorganisms on the map. Nat. Rev. Microbiol. 4.

McMurdie, P.J., and S. Holmes. 2013. Phyloseq: an R package for reproducible interactive analysis and graphics of microbiome census data. PLoS ONE 8 (4).

Medina, N., and J. Vandermeer. 2023. Developing systems theory in soil agroecology: incorporating heterogeneity and dynamic instability. Front. Environ. Sci. 11.

Medina, N., L. Schmitt, I. Perfecto, et al. 2026. Crown-to-ground: above- and below-ground links mediated by arboreal ants and host tree modify soil aggregation, infiltration, and chemistry. Appl. Soil Ecol. 220.

Morin, M.A., A.J. Morrison, M.J. Harms, et al. 2022. Higher-order interactions shape microbial interactions as microbial community complexity increases. Sci. Rep. 12 (1).

Morris, J.J., R.E. Lenski, and E.R. Zinser. 2012. The Black Queen Hypothesis: evolution of dependencies through adaptive gene loss. mBio 3 (2).

Mougi, A. 2019. Adaptive migration promotes food web persistence. Sci. Rep. 9 (1).

Muscarella, M.E., C.M. Boot, C.D. Broeckling, et al. 2019. Resource heterogeneity structures aquatic bacterial communities. ISME J. 13(9).

Myers, J.M., A.E. Bonds, R.A. Clemons, et al. 2020. Survey of early-diverging lineages of fungi reveals abundant and diverse mycoviruses. Edited John W. Taylor. mBio 11 (5).

Nadell, C.D., K. Drescher, and K.R. Foster. 2016. Spatial structure, cooperation and competition in biofilms. Nat. Rev. Microbiol. 14 (9).

Nair, R.R., M. Vasse, S. Wielgoss, et al. 2019. Bacterial predator-prey coevolution accelerates genome evolution and selects on virulence-associated prey defences. Nat. Commun. 10 (1).

Narsing Rao, M.P., Z.-H. Luo, Z.-Y. Dong, et al. 2022. Metagenomic analysis further extends the role of Chloroflexi in fundamental biogeochemical cycles. Environ. Res. 209.

Nasslahsen, B., Y. Prin, H. Ferhout, et al. 2022. Mycorrhizae helper bacteria for managing the mycorrhizal soil infectivity. Front. Soil Sci. 2 (November).

Nelson, M.B., A.C. Martiny, and J.B.H. Martiny. 2016. Global biogeography of microbial nitrogen-cycling traits in soil. PNAS 113 (29).

Nemergut, D.R., S.K. Schmidt, T. Fukami, et al. 2013. Patterns and processes of microbial community assembly. Microbiol. Mol. Biol. Rev. 77 (3).

Neumann, M., S. Echeverria, and H. Hasenauer. 2023. A simple concept for estimating deadwood carbon in forests. Carbon Manag. 14 (1).

Newman, M.E.J. 1996. Self-organized criticality, evolution and the fossil extinction record. Proc. R. Soc. B 263 (1376).

Nguyen, N.H., D. Smith, K. Peay, et al. 2015. Parsing ecological signal from noise in next generation amplicon sequencing. New Phytol. 205 (4).

Niehaus, L., I. Boland, M. Liu, et al. 2019. Microbial coexistence through chemical-mediated interactions. Nat. Commun. 10 (1).

Nilsson, R.H., K.-H. Larsson, A.F.S. Taylor, et al. 2019. The UNITE database for molecular identification of fungi: [] dark taxa and parallel [taxonomy]. Nucleic Acids Res. 47 (D1).

Ning, D., M. Yuan, L. Wu, et al. 2020. A quantitative framework reveals ecological drivers of grassland microbial community assembly in response to warming. Nat. Commun. 11 (1).

Oksanen, J., G.L. Simpson, F.G. Blanchet, et al. 2026. vegan: community ecology package, v2.7-6.

Ontiveros, V.J., J.A. Capitán, E.O. Casamayor, et al. 2023. Colonization–persistence trade-offs in natural bacterial communities. Proc. R. Soc. B 290 (2002).

Or, D., B.F. Smets, J.M. Wraith, et al. 2007. Physical constraints affecting bacterial habitats and activity in unsaturated porous media – a review. Adv. Water Resour. 30 (6–7).

Orive, M.E., M. Barfield, and R.D. Holt. 2023. Partial clonality expands the opportunity for spatial adaptation. Am. Nat., July, 726335.

Orr, H.A. 2009. Fitness and its role in evolutionary genetics. Nat. Rev. Genet. 10 (8).

Ostling, A. 2000. Self-similarity and clustering in the spatial distribution of species. Science 290 (5492).

Pacheco, A.R., M. Moel, and D. Segrè. 2019. Costless metabolic secretions as drivers of interspecies interactions in microbial ecosystems. Nat. Commun. 10 (1).

Pachepsky, Y., and R.L. Hill. 2017. Scale and scaling in soils. Geoderma 287.

Pedersen, E.J., D.L. Miller, G.L. Simpson, et al. 2019. Hierarchical generalized additive models in ecology: an introduction with mgcv. PeerJ 7.

Perfect, E., N.B. McLaughlin, B.D. Kay, et al. 1996. An improved fractal equation for the soil water retention curve. Water Resour. Res. 32 (2).

Perfect, E., V. Rasiah, and B.D. Kay. 1992. Fractal dimensions of soil aggregate-size distributions calculated by number and mass. Soil Sci. Soc. Am. J. 56 (5).

Perfecto, I., and J. Vandermeer. 2010. The agroecological matrix as alternative to the land-sparing/agriculture intensification model. PNAS 107 (13).

Philpott, S.M. 2006. Ant patchiness: a spatially quantitative test in coffee agroecosystems. Naturwissenschaften 93 (8).

Phukhamsakda, C., R.H. Nilsson, C.S. Bhunjun, et al. 2022. Numbers of fungi: [] traditional taxonomic studies and challenges of metabarcoding. Fungal Divers. 114 (1).

Poggio, L., L.M. de Sousa, N.H. Batjes, et al. 2021. SoilGrids 2.0: producing soil information for the globe with quantified spatial uncertainty. SOIL 7 (1).

Põlme, S., K. Abarenkov, R.H. Nilsson, et al. 2020. FungalTraits: a user-friendly traits database of fungi and fungus-like stramenopiles. Fungal Divers. 105 (1).

Porse, A., L.J. Jahn, M.M.H. Ellabaan, et al. 2020. Dominant resistance and negative epistasis can limit the co-selection of de novo resistance mutations and antibiotic resistance genes. Nat. Commun. 11 (1).

Qian, J.J., and E. Akçay. 2020. The balance of interaction types determines the assembly and stability of ecological communities. Nat. Ecol. Evol. 4 (3).

Quast, C., E. Pruesse, P. Yilmaz, et al. 2012. The SILVA ribosomal RNA gene database project: improved data processing and web-based tools. Nucleic Acids Res. 41 (D1).

R Core Team. 2023. R: a language and environment for statistical computing, v4.3. R Foundation for Statistical Computing, Vienna, Austria.

R Core Team. 2026. R: a language and environment for statistical computing, v4.6. R Foundation for Statistical Computing, Vienna, Austria.

Rabot, E., M. Wiesmeier, S. Schlüter, et al. 2018. Soil structure as an indicator of soil functions: a review. Geoderma 314.

Rebelo, J.S., C.P.F. Domingues, F. Monteiro, et al. 2021. The power of dying slowly - persistence as unintentional dormancy. bioRxiv.

Rillig, M.C., J. Antonovics, T. Caruso, et al. 2015. Interchange of entire communities: microbial community coalescence. Trends Ecol. Evol. 30 (8).

Rillig, M.C., L.A.H. Muller, and A. Lehmann. 2017. Soil aggregates as massively concurrent evolutionary incubators. ISME J. 11 (9).

Rivett, D.W., S.B. Mombrikotb, H.S. Gweon, et al. 2021. Bacterial communities in larger islands have reduced temporal turnover. ISME J. 15 (10).

Rolling, T., B. Zhai, J. Frame, et al. 2022. Customization of a DADA2-based pipeline for fungal internal transcribed spacer 1 (ITS1) amplicon data sets. JCI Insight.

Salazar, A., B.N. Sulman, and J.S. Dukes. 2018. Microbial dormancy promotes microbial biomass and respiration across pulses of drying-wetting stress. Soil Biol. Biochem. 116 (January).

Sansupa, C., S.F.M. Wahdan, S. Hossen, et al. 2021. Can we use functional annotation of prokaryotic taxa (FAPROTAX) to assign the ecological functions of soil bacteria? Appl. Sci. 11 (2).

Scheffer, M., J. Bascompte, W.A. Brock, et al. 2009. Early-warning signals for critical transitions. Nature 461 (7260).

Scheuerl, T., M. Hopkins, R.W. Nowell, et al. 2020. Bacterial adaptation is constrained in complex communities. Nat. Commun. 11 (1).

Schliep, K.P. 2011. Phangorn: phylogenetic analysis in R. Bioinformatics 27 (4).

Schloss, P.D. 2020. Reintroducing mothur: 10 years later. Appl. Environ. Microbiol. 86 (2).

Schloss, P.D., S.L. Westcott, T. Ryabin, et al. 2009. Introducing mothur: open-source, platform-independent, community-supported software for describing and comparing microbial communities. Appl. Environ. Microbiol. 75 (23).

Schoch, C.L., K.A. Seifert, S. Huhndorf, et al. 2012. Nuclear ribosomal internal transcribed spacer (ITS) region as a universal DNA barcode marker for fungi. PNAS 109 (16).

See, C.R., A.B. Keller, S.E. Hobbie, et al. 2022. Hyphae move matter and microbes to mineral microsites: integrating the hyphosphere into conceptual models of soil organic matter stabilization. Glob. Change Biol. 28.

Serván, C.A., J.A. Capitán, J. Grilli, et al. 2018. Coexistence of many species in random ecosystems. Nat. Ecol. Evol. 2 (8).

Seth, E.C., and M.E. Taga. 2014. Nutrient cross-feeding in the microbial world. Front. Microbiol. 5 (July).

Sexstone, A.J., N.P. Revsbech, T.B. Parkin, et al. 1985. Direct measurement of oxygen profiles and denitrification rates in soil aggregates. Soil Sci. Soc. Am. J. 49 (3).

Simpson, G.L. 2024. Gratia: an R package for exploring generalized additive models. J. Open Source Softw. 9 (104).

Six, J., H. Bossuyt, S. Degryze, et al. 2004. A history of research on the link between (micro)aggregates, soil biota, and soil organic matter dynamics. Soil Tillage Res. 79 (1).

Six, J., E.T. Elliott, and K. Paustian. 2000. Soil macroaggregate turnover and microaggregate formation: a mechanism for C sequestration under no-tillage agriculture. Soil Biol. Biochem. 32 (14).

Six, J., and K. Paustian. 2014. Aggregate-associated soil organic matter as an ecosystem property and a measurement tool. Soil Biol. Biochem. 68.

Smith, G.R., B.S. Steidinger, T.D. Bruns, et al. 2018. Competition–colonization tradeoffs structure fungal diversity. ISME J. 12 (7).

Sokol, N.W., E.D. Whalen, A. Jilling, et al. 2022. Global distribution, formation and fate of mineral-associated soil organic matter under a changing climate: a trait-based perspective. Funct. Ecol. 36 (6).

Soliveres, S., F.T. Maestre, W. Ulrich, et al. 2015. Intransitive competition is widespread in plant communities and maintains their species richness. Edited Marcel Holyoak. Ecol. Lett. 18 (8).

Sorensen, J.W., and A. Shade. 2020. Dormancy dynamics and dispersal contribute to soil microbiome resilience. Philos. Trans. R. Soc. B 375 (1798).

Sprunger, C.D. 2015. Root production and soil C accumulation in annual, perennial, and diverse cropping sys.

Stamati, F.E., N.P. Nikolaidis, S. Banwart, et al. 2013. A coupled carbon, aggregation, and structure turnover (CAST) model for topsoils. Geoderma 211–212.

Stegen, J.C., X. Lin, J.K. Fredrickson, et al. 2013. Quantifying community assembly processes and identifying features that impose them. ISME J. 7 (11).

Stewart, S.B., A.P. O’Grady, D.S. Mendham, et al. 2022. Digital tools for quantifying the natural capital benefits of agroforestry: a review. Land 11 (10).

Swain, A., L. Fussell, and W.F. Fagan. 2022. Higher-order effects, continuous species interactions, and trait evolution shape microbial spatial dynamics. PNAS 119 (1).

Tabi, A., F. Pennekamp, F. Altermatt, et al. 2020. Species multidimensional effects explain idiosyncratic responses of communities to environ. change. Nat. Ecol. Evol. 4 (8).

Talbot, J.M., T.D. Bruns, J.W. Taylor, et al. 2014. Endemism and functional convergence across the North American soil mycobiome. PNAS 111 (17).

Tan, J.Y., T.E. Saleski, and X.N. Lin. 2022. The effect of droplet size on syntrophic dynamics in droplet-enabled microbial co-cultivation. Edited Konstantinos Papadimitriou. PLoS ONE 17 (3).

Taylor, A.J., K. Yahara, B. Pascoe, et al. 2021. A two-hit epistasis model prevents core genome disharmony in recombining bacteria. Preprint. Microbiology.

Taylor, D.L., W.A. Walters, N.J. Lennon, et al. 2016. Accurate estimation of fungal diversity and abundance through improved lineage-specific primers optimized for Illumina amplicon sequencing. Edited D. Cullen. Appl. Environ. Microbiol. 82 (24).

Tecon, R., and D. Or. 2017. Biophysical processes supporting the diversity of microbial life in soil. FEMS Microbiol. Rev. 41 (5).

Tedersoo, L., S. Anslan, M. Bahram, et al. 2020. Identifying the unidentified fungi: a global-scale long-read third-generation sequencing approach. Fungal Divers. 103 (1).

Tisdall, J.M., and J.M. Oades. 1982. Organic matter and water-stable aggregates in soils. J. Soil Sci. 33 (2).

Toju, H., K.G. Peay, M. Yamamichi, et al. 2018. Core microbiomes for sustainable agroecosystems. Nat. Plants 4 (5

Totsche, K.U., W. Amelung, M.H. Gerzabek, et al. 2018. Microaggregates in soils. J. Plant Nutr. Soil Sci. 181 (1).

Treves, D.S., B. Xia, J. Zhou, et al. 2003. A two-species test of the hypothesis that spatial isolation influences microbial diversity in soil. Microb. Ecol. 45 (1

Trubl, G., H.B. Jang, S. Roux, et al. 2018. Soil viruses are underexplored players in [C] processing. mSystems 3 (5).

Turcotte, D.L. 1986. Fractals and fragmentation. J. Geophys. Res. 91 (B2).

Tyler, S.W., and S.W. Wheatcraft. 1992. Fractal scaling of soil particle-size distributions: analysis and limitations. Soil Sci. Soc. Am. J. 56 (2).

Van Rossum, T., P. Ferretti, O.M. Maistrenko, et al. 2020. Diversity within species: interpreting strains in microbiomes. Nat. Rev. Microbiol. 18 (9).

Vandermeer, J. 2011. Intransitive loops in ecosystem models: from stable foci to heteroclinic cycles. Ecol. Complex. 8 (1).

Vandermeer, J. 2021. The meta-Allee effect: a generalization from intermittent metapopulations. Ecol. Complex. 46 (March).

Vandermeer, J., and D. Jackson. 2018. Stabilizing intransitive loops: self-organized spatial structure and disjoint time frames in the coffee agroecosystem. Ecosphere 9 (12).

Vandermeer, J., I. Armbrecht, A. de la Mora, et al. 2019. The community ecology of herbivore regulation in an agroecosystem: lessons from complex systems. BioScience 69 (12).

Vandermeer, J., Z. Hajian-Forooshani, N. Medina, et al. 2021. New forms of structure in ecosystems revealed with the Kuramoto model. R. Soc. Open Sci. 8 (3): rsos.210122, 210122.

Vandermeer, J., I. Perfecto, and S.M. Philpott. 2008. Clusters of ant colonies and robust criticality in a tropical agroecosystem. Nature 451 (7177

Vellend, M. 2010. Conceptual synthesis in community ecology. Q. Rev. Biol. 85 (2).

Vellend, M., D.S. Srivastava, K.M. Anderson, et al. 2014. Assessing the relative importance of neutral stochasticity in ecological communities. Oikos.

Vet, S., L. Gelens, and D. Gonze. 2020. Mutualistic cross-feeding in microbial systems generates bistability via an Allee effect. Sci. Rep. 10 (1).

Větrovský, T., P. Kohout, M. Kopecký, et al. 2019. A meta-analysis of global fungal distribution reveals climate-driven patterns. Nat. Commun. 10 (1).

Vila, J.C.C., M.L. Jones, M. Patel, et al. 2019. Uncovering the rules of microbial community invasions. Nat. Ecol. Evol. 3 (8).

Vogel, H.-J., M. Balseiro-Romero, A. Kravchenko, et al. 2022. A holistic perspective on soil architecture is needed as a key to soil functions. Eur. J. Soil Sci. 73 (1).

Wang, B., P.E. Brewer, H.H. Shugart, et al. 2019. Soil aggregates as biogeochemical reactors and implications for soil–atmosphere exchange of greenhouse gases – a concept. Glob. Change Biol. 25 (2).

Wang, L., T.S. George, and G. Feng. 2024. Concepts and consequences of the hyphosphere core microbiome for arbuscular mycorrhizal fungal fitness and function. New Phytol. 242.

Wang, Q., G.M. Garrity, J.M. Tiedje, et al. 2007. Naïve Bayesian classifier for rapid assignment of rRNA sequences into the new bacterial taxonomy. Appl. Environ. Microbiol. 73 (16).

Wang, X., Y. Wu, W. Zhao, et al. 2025. The rhizosphere and hyphosphere differentially regulate microbiomes and nutrient cycling within soil aggregates in an ectomycorrhiza-dominated forest. Geoderma 463.

Wang, X.-W., and Y.-Y. Liu. 2021. Characterizing scaling laws in gut microbial dynamics from time series data: caution is warranted. Preprint. Microbiology.

Wang, Y., K. Zhu, X. Chen, et al. 2024. Stochastic and deterministic assembly processes of bacterial communities in different soil aggregates. Appl. Soil Ecol. 193.

Wang, Y.P., J. Jiang, B. Chen-Charpentier, et al. 2016. Responses of two nonlinear microbial models to warming and increased carbon input. Biogeosciences 13 (4).

Waring, B.G., R. Adams, S. Branco, et al. 2016. Scale-dependent variation in nitrogen cycling and soil fungal communities along gradients of forest composition and age in regenerating tropical dry forests. New Phytol. 209 (2).

Werner, E.E. 1992. Individual behavior and higher-order species interactions. Am. Nat. 140 (November).

West, S.A., A.S. Griffin, A. Gardner, et al. 2006. Social evolution theory for microorganisms. Nat. Rev. Microbiol. 4 (8).

Wickham, H., R. François, L. Henry, et al. 2023. Dplyr: a grammar of data manipulation. dplyr.tidyverse.org, github.com/tidyverse/dplyr.

Wickham, H. D. Vaughan, and M. Girlich. 2023. Tidyr: tidy messy data. tidyr.tidyverse.org, github.com/tidyverse/tidyr.

Wilhelm, R.C., J.P. Amsili, K.S.M. Kurtz, et al. 2023. Ecological insights into soil health according to the genomic traits and environment-wide associations of bacteria in agricultural soils. ISME Commun. 3 (1).

Wilpiszeski, R.L., J.A. Aufrecht, S.T. Retterer, et al. 2019. Soil aggregate microbial communities: towards understanding microbiome interactions at biologically relevant scales. Appl. Environ. Microbiol. 85 (14).

Wisnoski, N.I., M.A. Leibold, and J.T. Lennon. 2019. Dormancy in metacommunities. Am. Nat. 194 (2).

Wood, S.N. 2017. Generalized additive models: an introduction with R, 2nd ed. Chapman and Hall/CRC.

Wright, E.S. 2016. Using DECIPHER v2.0 to analyze big biological sequence data in R. R J. 8 (1).

Yonatan, Y., G. Amit, J. Friedman, et al. 2022. Complexity–stability trade-off in empirical microbial ecosystems. Nat. Ecol. Evol. 6 (6).

